# Beyond uncertainty: Shaping exploratory motivation through diagnosticity and volatility

**DOI:** 10.64898/2026.12.25.776732

**Authors:** Takuma Miyaguchi, Shin Nishimura, Kazutaka Ueda, Hideyoshi Yanagisawa

**Author notes:** Corresponding author (HY).

## Abstract

Curiosity drives exploration toward uncertain options, yet uncertainty alone does not make an option informative: exploration is worthwhile only when the uncertainty is expected to be resolved by sampling. This expected uncertainty reduction is formally captured by mutual information (hereafter, *MI*), but because mutual information covaries strongly with uncertainty (hereafter, *H*) in temporally structured tasks, their respective contributions to exploratory behavior and neural activity remain unclear. Using active inference, we derived how two environmental design variables—diagnosticity (the precision of the observation model) and volatility (the uncertainty of state transitions)—systematically influence mutual information, and used agent-based simulations to design a two-armed bandit task in which between-option differences in *H* and *MI* could be dissociated. We tested their contributions using computational model comparison of participants’ choices and fMRI. Behavioral model comparison strongly favored a posterior-entropy-adjusted MI model over both an uncertainty model and a standard MI model, indicating that accounting for expected uncertainty reduction in addition to prior uncertainty better explained participants’ choices. In a complementary analysis, participants also preferentially selected the higher-MI option when the options did not differ in uncertainty or expected reward. Whole-brain analysis revealed a positive association between MI differences and activity in the left posterior parietal cortex near the intraparietal sulcus after controlling for uncertainty differences, expected reward differences, and response time. In contrast, the a priori right rostrolateral prefrontal cortex (RLPFC) region of interest showed no significant association with MI differences, whereas an uncertainty-related association was observed at an uncorrected significance level. Together, these behavioral and neural findings suggest that incorporating expected information gain in addition to uncertainty provides a more comprehensive account of exploratory behavior and its associated neural activity. This computational framework offers a principled approach to shaping exploratory motivation through diagnosticity and volatility.

**Author summary:** People are drawn to exploring uncertain options, but uncertainty alone does not make exploration valuable. An uncertain option is worth trying when its outcome is expected to reduce uncertainty. If an outcome is completely random and unrelated to the underlying state, observing it teaches us nothing. Distinguishing uncertainty from expected learning has been difficult because they often change together. Using an active inference model, we studied how two environmental features influence expected learning: how clearly outcomes reveal hidden states (diagnosticity) and how much those states change over time (volatility). We used simulations to design a gambling task that separated uncertainty from expected learning, and examined participants’ choices and brain activity. Comparing computational models showed that participants’ choices were better explained when expected uncertainty reduction was considered alongside uncertainty, rather than uncertainty alone. In a complementary analysis, participants preferred more informative options even when uncertainty and expected reward were equal. Activity in the left parietal cortex was also associated with differences in expected learning after accounting for uncertainty. These findings provide a computational framework for understanding and potentially shaping the motivation to explore.

## Introduction

Across a wide range of domains, including learning, creativity, and entertainment, a central challenge is how to promote and sustain curiosity that drives exploration and information seeking. However, a unified mathematical framework that consistently explains the mechanisms underlying curiosity and enables its eliciting conditions to be predicted and manipulated has yet to be sufficiently established [1]. Moreover, inquiry and curiosity interact dynamically. Information obtained through inquiry can evoke new questions and curiosity, which may in turn prompt further inquiry. Therefore, designing self-sustaining inquiry requires a framework that quantitatively characterizes the conditions under which curiosity increases, how it changes as inquiry unfolds, and how these dynamics can be systematically influenced. In the present study, we focus on the aspect of curiosity that motivates exploration to acquire information about the environment.

In active inference [2] and the inquiry cycle model [3], both of which are based on the free energy principle [4], the mutual information *I*(*s*; *o* | *π*) between predicted observations *o* and hidden states *s* under a policy *π* (hereafter, *MI*) has been proposed as a computational measure of epistemic value that motivates exploration aimed at acquiring information about hidden states. Here, observations *o* represent sensory data or cues that an agent can obtain from the environment, whereas hidden states *s* represent environmental causes that generate observations but cannot be directly observed. A policy *π* represents an action or sequence of actions available to the agent.

Mutual information *MI* can be expressed as follows:

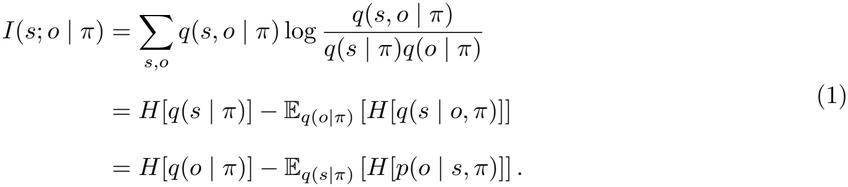

Here, entropy is defined as

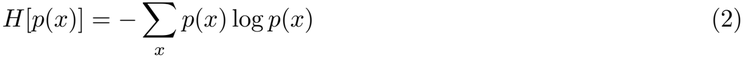

and quantifies the uncertainty of a probability distribution. In Eq. (1), the first term, *H*[*q*(*s* | *π*)], represents uncertainty about the hidden state before an observation is obtained, whereas the second term, E_*q*(*o*|*π*)_[*H*[*q*(*s* | *o, π*)]], represents the uncertainty expected to remain after the observation is obtained. Thus, mutual information *MI* represents the extent to which an observation obtained under policy *π* is expected to reduce uncertainty about the hidden state, that is, the expected information gain.

This distinction is important for understanding exploration. Whereas uncertainty *H*[*q*(*s* | *π*)] (hereafter, *H*) represents “how much is unknown before acting,” mutual information *MI* represents “how much is expected to become known through the action.” Even when an object is highly uncertain, if the resulting observations provide little discrimination among hidden states, exploration will produce little reduction in uncertainty, and mutual information *MI* will consequently be small. In active inference, this expected information gain constitutes the epistemic value component of expected free energy and provides an account of why agents explore options that are expected to resolve uncertainty, rather than options that are merely uncertain.

Building on this formulation, we introduce diagnosticity and volatility as two design variables for shaping environments that motivate exploration and examine how they jointly influence mutual information. As shown in Eq. (1), mutual information depends both on uncertainty about the state before observation and on the uncertainty expected to remain after observation. These two components can be influenced by volatility and diagnosticity, respectively. Diagnosticity represents how clearly an observation identifies a hidden state given that state and corresponds to the precision of the observation model *p*(*o* | *s*). Higher diagnosticity reduces the uncertainty expected to remain after an observation. In contrast, volatility represents uncertainty in state transitions and increases the entropy of the predictive distribution over future states, *q*(*s* | *π*). Thus, volatility creates room for information gain, whereas diagnosticity ensures that this uncertainty can actually be reduced through observation. This relationship suggests that curiosity-driven exploration may be systematically shaped by manipulating diagnosticity and volatility.

Whether this relationship can be used to design curiosity-driven exploration, however, depends on whether exploration is guided by current uncertainty *H* itself or by mutual information *MI*, which represents the expected reduction of uncertainty. This question has not yet been adequately resolved. Tomov et al. [5] and Badre et al. [6] reported that activity in the right rostrolateral prefrontal cortex (RLPFC) was associated with relative uncertainty between two options. However, these studies did not analyze mutual information *MI*, and the contributions of uncertainty *H* and its expected reduction were not distinguished. As Eq. (1) shows, when other factors are held constant, mutual information *MI* can increase with prior uncertainty. Therefore, activity previously associated with relative uncertainty may instead have reflected between-option differences in expected information gain. In particular, in tasks with a temporal structure in which beliefs are sequentially updated through observations, uncertainty *H* and mutual information *MI* tend to covary strongly, making it computationally challenging to manipulate them independently. To our knowledge, no previous study has dissociated current uncertainty from its expected reduction in a temporally structured task and directly compared their contributions to exploratory behavior and neural activity.

In the present study, we used an active inference model to derive how diagnosticity and volatility shape mutual information *MI* and, based on this principle, used agent-based simulations to design a two-armed bandit task in which between-option differences in uncertainty *H* and mutual information *MI* could be dissociated. Using this task, we investigated whether expected uncertainty reduction contributes to exploratory decision-making beyond uncertainty alone. Specifically, we compared an uncertainty model, a standard mutual information model, and a posterior-entropy-adjusted MI model, together with a random-choice baseline, to examine whether accounting for expected uncertainty reduction in addition to prior uncertainty improved the explanation of participants’ choices. We also examined whether neural activity was associated with between-option differences in mutual information *MI* after controlling for differences in uncertainty *H*. We further examined the right RLPFC, which has previously been associated with relative uncertainty, to test whether earlier findings might instead have reflected differences in mutual information *MI*.

Behavioral model comparison strongly favored the posterior-entropy-adjusted MI model over both the uncertainty and standard mutual information models, indicating that accounting for expected uncertainty reduction in addition to prior uncertainty improves the explanation of participants’ choices. Whole-brain analysis revealed a positive association between differences in mutual information *MI* and activity in the left posterior parietal cortex after controlling for differences in uncertainty *H*, expected reward, and response time. In contrast, the a priori right RLPFC ROI showed no significant association with mutual information differences, whereas a positive association with uncertainty differences was observed at the uncorrected significance level. Together, these behavioral and neural findings suggest that considering expected information gain in addition to uncertainty provides a more comprehensive account of exploratory decision-making and its associated neural activity. Furthermore, by introducing diagnosticity and volatility as design variables that systematically influence mutual information *MI*, this study provides a computational framework for designing environments that motivate exploration of hidden states.

## Results

### The impact of diagnosticity and volatility on mutual information *I*(*s*; *o* | *π*)

To gain insight into the design and control of curiosity, we derived the conditions under which mutual information *MI* increases. As shown in Eq. (1), mutual information *MI* is computed from the entropies of two distributions, *q*(*s* | *π*) and *q*(*s* | *o, π*). Mutual information *MI* can be predicted from the uncertainty of the predictive distribution *q*(*s* | *π*) and the precision of the observation model *p*(*o* | *s*), both of which are involved in computing these distributions.

Fig 1 shows the results of mutual information *MI* when manipulating the uncertainty of *q*(*s* | *π*) and the precision of *p*(*o* | *s*). The precision of *p*(*o* | *s*) can be interpreted as diagnosticity, as it reflects how well observations discriminate between states. The uncertainty of *q*(*s* | *π*) is determined by both the uncertainty in the current belief distribution and the uncertainty of the state transition model *q*(*s*_*τ*+1_ | *s*_*τ*_ , *π*). Therefore, variation along the y-axis in Fig 1 reflects the influence of volatility (i.e., uncertainty in the state transition model) on mutual information *MI*. Fig 1 shows that mutual information *MI* is high when both volatility and diagnosticity are high.

**Fig 1.**
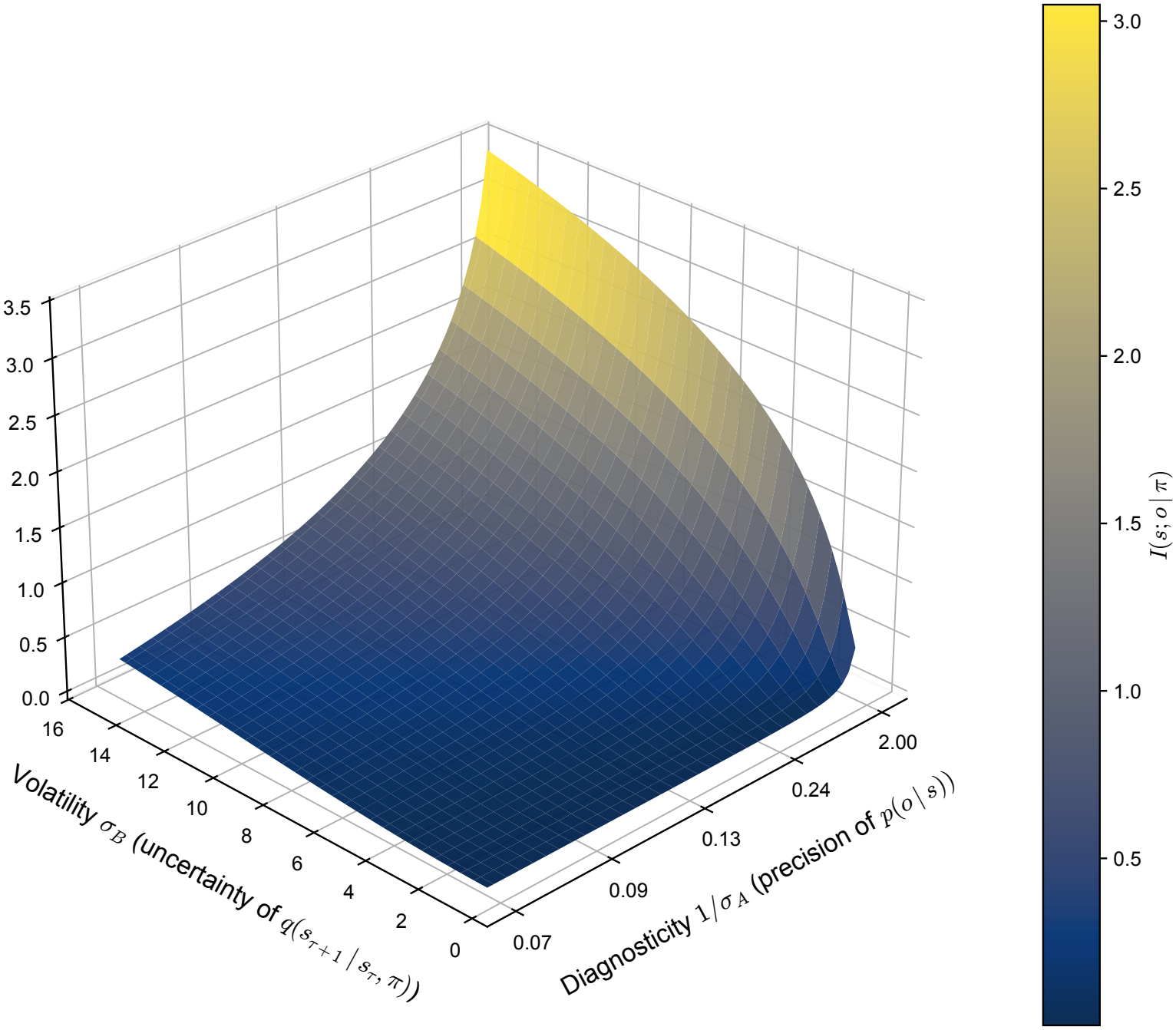
Effect of diagnosticity 1*/σ*_*A*_ (precision of observation model *p*(*o* | *s*)) and volatility *σ*_*B*_ (uncertainty of state transition *q*(*s*_*τ*+1_ | *s*_*τ*_ , *π*)) on the mutual information *I*(*s*; *o* | *π*)

### How diagnosticity and volatility shape differences in uncertainty *H*[*q*(*s* | *π*)] and mutual information *I*(*s*; *o* | *π*)

We employed a two-armed bandit task to study decision-making under uncertainty. At the beginning of each block, participants did not know the mean payoff of each slot, but were informed about the diagnosticity and volatility of each slot. Diagnosticity was presented to participants as the numerical value of the standard deviation of the Gaussian distribution that governs the payoffs (with smaller standard deviations indicating higher diagnosticity). The mean payoff changed over trials according to Gaussian noise. Volatility was presented as the numerical value of the standard deviation of the Gaussian noise. In the active inference framework, diagnosticity corresponds to the precision of the observation model, while volatility corresponds to the uncertainty of the state transition model.

To examine the neural correlates of the differences in mutual information *MI* while controlling for the differences in uncertainty *H* between slots, we needed to observe three types of trials, as shown in Table 1. *TA*_0_ denotes trials in which both the difference in *I*(*s*; *o* | *π*) and the difference in *H*[*q*(*s* | *π*)] are small. *TA*_*I*_ denotes trials with a large difference in *I*(*s*; *o* | *π*) but a small difference in *H*[*q*(*s* | *π*)]. *TA*_*H*_ denotes trials with a small difference in *I*(*s*; *o* | *π*) but a large difference in *H*[*q*(*s* | *π*)]. These trial types guided the design of experimental conditions in which differences in mutual information *MI* and uncertainty *H* could be dissociated, enabling their associations with neural activity to be examined using continuous parametric modulators.

**Table 1.**
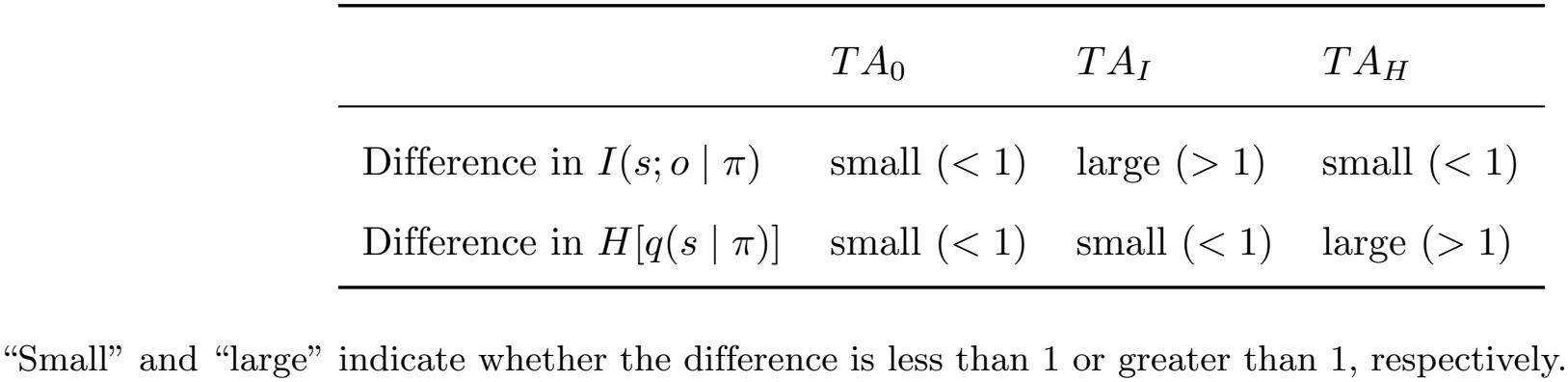
Trial classification based on differences in mutual information *I*(*s*; *o* | *π*) and uncertainty *H*[*q*(*s* | *π*)] between slots.

|  | *TA*<sub>0</sub> | *TA<sub>I</sub>* | *TA<sub>H</sub>* |
|---|---|---|---|
| Difference in *I*(*s*; *o* \| *π*) | small (< 1) | large (> 1) | small (< 1) |
| Difference in *H*[*q*(*s* \| *π*)] | small (< 1) | small (< 1) | large (> 1) |

“Small” and “large” indicate whether the difference is less than 1 or greater than 1, respectively.

To generate experimental conditions in which *TA*_0_, *TA*_*I*_ , and *TA*_*H*_ could be observed, we manipulated diagnosticity and volatility. Table 2 summarizes the designed conditions. In Condition 1, diagnosticity is maximal and there is no state transition. In Condition 2, there is a difference in diagnosticity between slots but no state transition. In Condition 3, there is both a difference in diagnosticity and state transitions.

**Table 2.** Experimental conditions with manipulated diagnosticity 1*/σ*_*A*_ and volatility *σ*_*B*_.

|  | Condition 1 | Condition 2 | Condition 3 |
|---|---|---|---|
| (*σ<sub>A</sub>*, *σ<sub>B</sub>*) of Slot 1 | (0.001, 0.001) | (0.001, 0.001) | (0.001, 4) |
| (*σ<sub>A</sub>*, *σ<sub>B</sub>*) of Slot 2 | (0.001, 0.001) | (12, 0.001) | (12, 4) |

*σ<sub>A</sub>* denotes the uncertainty of the observation model, and *σ<sub>B</sub>* denotes the uncertainty of the state transition model, both parameterized as the standard deviations of Gaussian distributions. In the experiment, the left–right positions of Slot 1 and Slot 2 were randomized across blocks.

Fig 2 shows examples of simulation results of differences in mutual information *MI* and uncertainty *H* experienced by an active inference agent under each condition. Trials 1, 3, and 4 in Condition 1 showed small differences in both mutual information *MI* and uncertainty *H*, and were therefore classified as *TA*_0_. Trial 1 in Condition 2 and Trials 1, 3, and 4 in Condition 3 showed large differences in mutual information *MI* but small differences in uncertainty *H*, and were classified as *TA*_*I*_ . Trials 3 and 4 in Condition 2 showed small differences in mutual information *MI* but large differences in uncertainty *H*, and were classified as *TA*_*H*_ . Simulations predicted the emergence of all three trial types (*TA*_0_, *TA*_*I*_ , and *TA*_*H*_) in Conditions 1 to 3.

**Fig 2.**
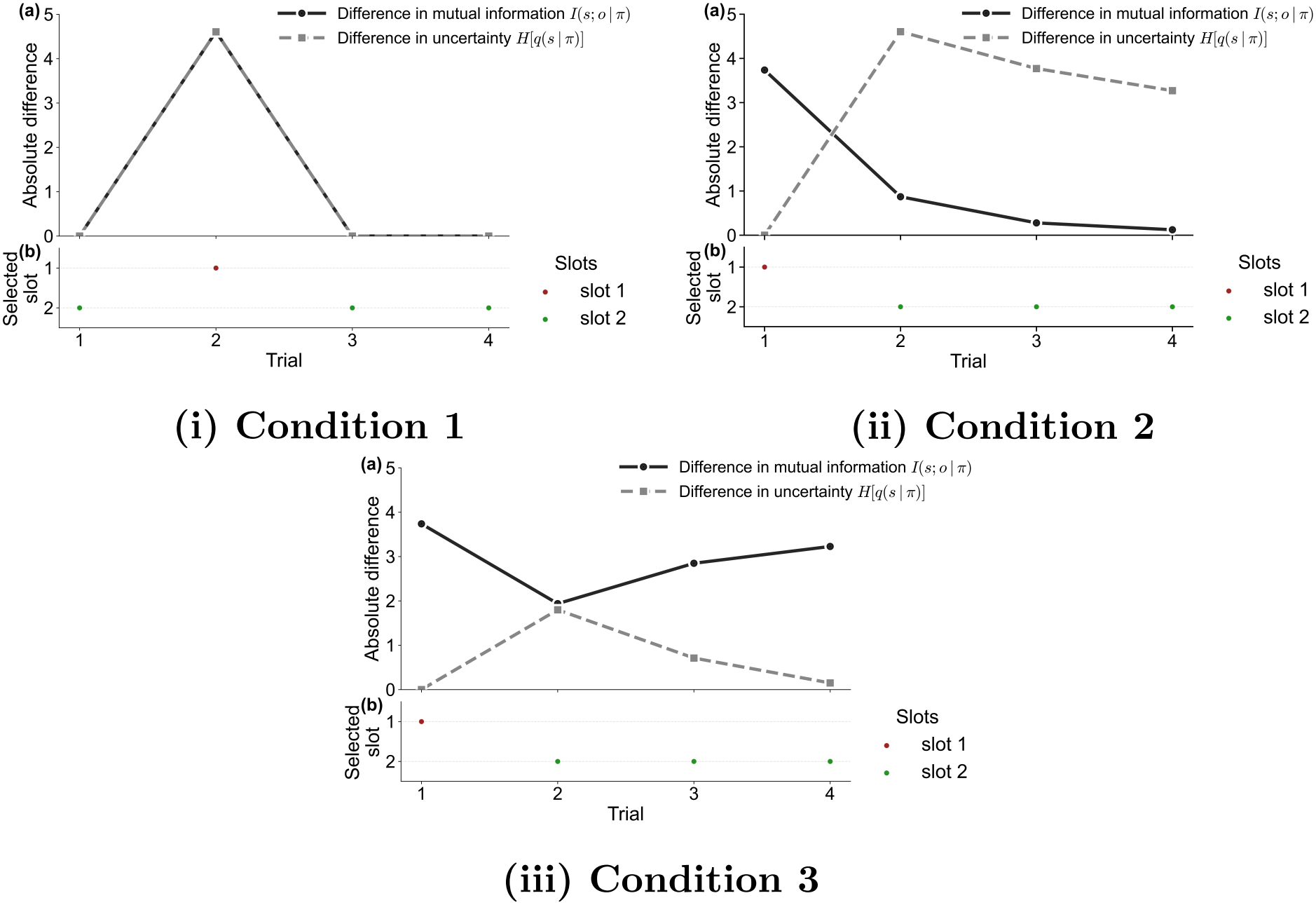
Simulation results from an active inference model illustrating (a) the differences in mutual information *I*(*s*; *o* |*π*) and uncertainty *H*[*q*(*s* | *π*)] between slots and (b) the selected slot across conditions (i–iii). As the simulation depends on stochastic action selection, the results shown here represent a single example.

### Behavioral results

We compared three active inference-based models and a random-choice baseline to explain participants’ choice behavior. The three active inference-based models shared the same pragmatic value term but differed in their formulation of epistemic value. The uncertainty model evaluated epistemic value based on uncertainty *H* before observation, whereas the mutual information model used mutual information *MI*, representing the expected reduction in uncertainty. The posterior-entropy-adjusted MI model extended the mutual information model by introducing a free parameter *λ* that controlled the contribution of expected posterior uncertainty.

The posterior-entropy-adjusted MI model yielded the lowest BIC in 22 of 40 participants (55.0%), whereas the uncertainty model, standard mutual information model, and random-choice model yielded the lowest BIC in 12 (30.0%), 5 (12.5%), and 1 (2.5%) participants, respectively. All three active inference-based models yielded lower aggregate BIC values than the random-choice baseline, and each outperformed the random-choice baseline in 39 of 40 participants. The median within-participant BIC improvement of the posterior-entropy-adjusted MI model relative to the uncertainty model was 3.17. The expected free energy formulations and aggregated model-fit statistics for the four models are summarized in Table 3.

**Table 3.** Comparison of three active inference-based models and a random-choice baseline for participants’ choice behavior.

| Model | Expected free energy | BIC | LL | Deviance |
|---|---|---|---|---|
| Uncertainty | −*H*<sub>π</sub> − *V*<sub>π</sub> | 7,218.82 | -3,288.84 | 6,577.69 |
| Mutual information | −(*H*<sub>π</sub> − *H̄*<sub>π</sub>) − *V*<sub>π</sub> | 7,592.56 | -3,475.71 | 6,951.42 |
| Posterior-entropy-adjusted MI | −(*H*<sub>π</sub> − λ*H̄*<sub>π</sub>) − *V*<sub>π</sub> | 6,977.26 | -3,061.21 | 6,122.41 |
| Random choice | — | 11,608.83 | -5,804.41 | 11,608.83 |

Values for BIC, LL, and deviance are summed across 40 participants. *H*_*π*_ = *H*[*q*(*s* | *π*)] denotes prior uncertainty, 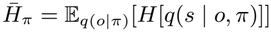 denotes expected posterior uncertainty, and *V*_*π*_ = E_*q*(*o*|*π*)_[ln *p*(*o* | *C*)] denotes pragmatic value. The weight *λ* was fixed at 0 for the uncertainty model, fixed at 1 for the mutual information model, and fitted for the posterior-entropy-adjusted MI model (0 *< λ <* 1). Choice precision *γ >* 0 was fitted separately for each participant in all three active inference-based models. The numbers of fitted parameters per participant were 3 (uncertainty), 3 (mutual information), 4 (posterior-entropy-adjusted MI), and 0 (random choice). The random-choice model assigned a probability of 0.5 to each option on each valid trial. BIC = Bayesian information criterion; LL = maximized log-likelihood; deviance = *−*2 LL. Lower BIC and deviance indicate better fit, whereas higher LL indicates better fit.

Random-effects Bayesian model selection strongly favored the posterior-entropy-adjusted MI model (protected exceedance probability [7], PXP = 0.9965; expected model frequency = 0.6349). The uncertainty, mutual information, and random-choice models had lower expected model frequencies of 0.2605, 0.0592, and 0.0454, respectively. The fitted parameter *λ*, which controls the contribution of expected posterior uncertainty, had a median of 0.247 (interquartile range: 0.146–0.410). Six participants had estimated *λ* values below 0.01. These results suggest that the posterior-entropy-adjusted MI model was more prevalent in the population than the other candidate models.

As a complementary analysis, we examined participants’ choices on the first trial of Conditions 2 and 3, in which the two slots differed in mutual information *MI* but not in uncertainty *H* or expected reward.

Participants chose the high-diagnosticity slot significantly more often than the low-diagnosticity slot (Wilcoxon signed-rank test, *n* = 40, *W* = 735.00, *z* = 4.37, *p <* 0.001, *r* = 0.69; S2 Fig).

### Neural correlates of differences in mutual information *I*(*s*; *o* | *π*) and uncertainty *H*[*q*(*s* | *π*)]

We scanned 40 participants (20 males, 20 females; age range: 20–40 years) using fMRI (functional magnetic resonance imaging) while they performed a two-armed bandit task. Participants were selected after screening to exclude individuals with extremely low levels of specific curiosity [8]. Before entering the scanner, participants received detailed instructions about the statistical structure of the task. They were also allowed to sample all types of slots while observing both the mean payoff and individual payoff outcomes. This enabled them to learn the relationship between the numerical standard deviation values and the actual variability of outcomes, and to distinguish between the variability in individual payoff outcomes associated with diagnosticity and the variability in changes in the mean payoff associated with volatility. Following this, participants completed three practice blocks and were then scanned.

At the start of each trial, participants viewed a screen displaying two slots and were given 3 seconds to consider which slot to choose (Fig 3). The screen displayed the numerical standard deviations representing the diagnosticity and volatility of each slot. In addition, from the second trial onward, the history of previous choices and payoff outcomes within the same block was shown. After 3 seconds, a red instruction cue prompting slot selection appeared. At that point, participants selected a slot by pressing a button. Thus, the neural activity analyzed in this study was temporally separated from the motor response associated with slot selection.

**Fig 3.**
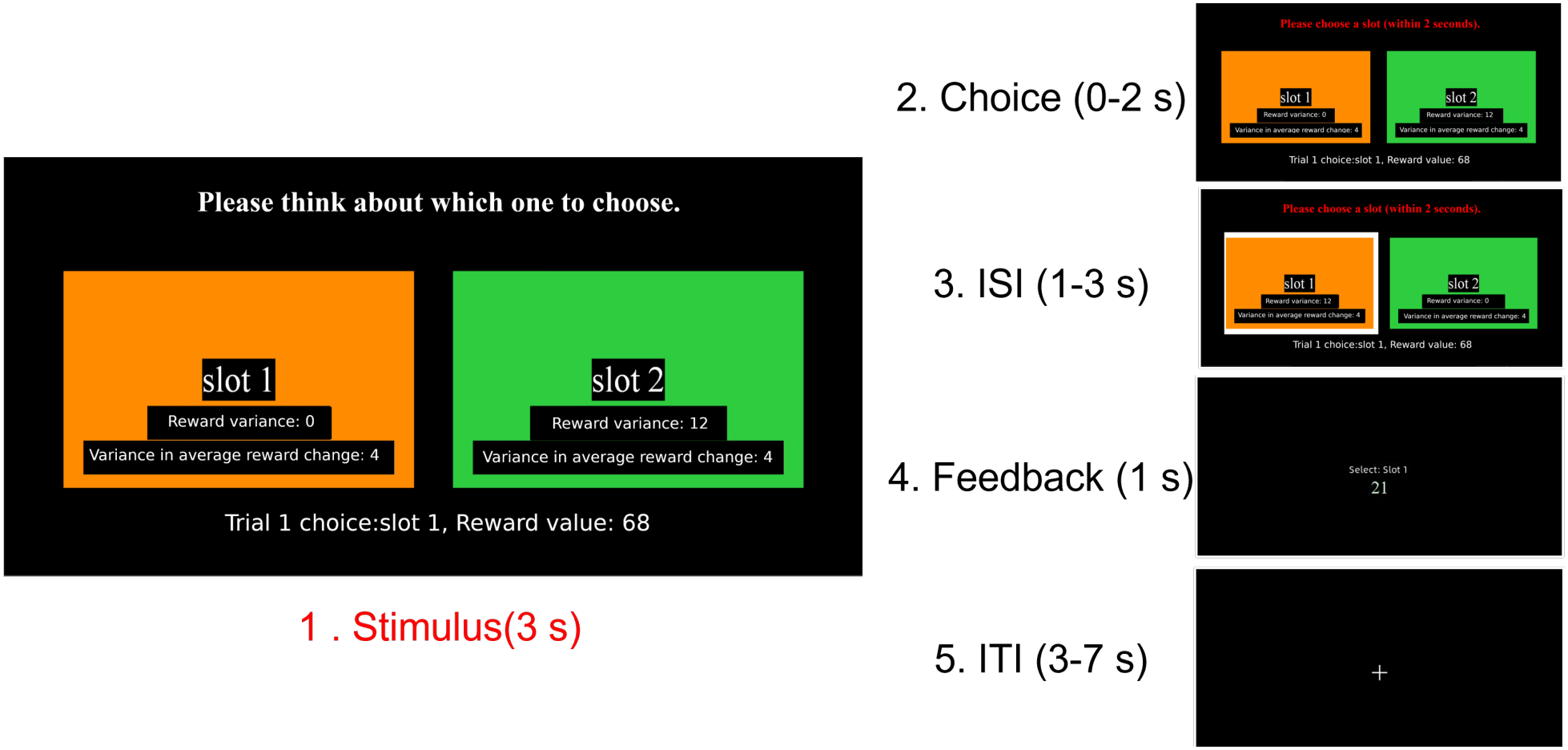
Trial structure. At trial onset, the diagnosticity and volatility parameters of each slot are displayed, together with the history of previous choices and payoff outcomes from the second trial onward. After a 3 s delay, an instruction cue prompting slot selection appears. After selecting a slot, participants observe the payoff outcome. Text was presented in Japanese in the actual experiment.

To examine the neural correlates of differences in mutual information *MI* while accounting for differences in uncertainty *H*, response time, and expected value, we conducted a whole-brain parametric modulation analysis. Rather than modeling the three trial types (*TA*_0_, *TA*_*I*_ , and *TA*_*H*_ ; Table 1) as separate regressors, we included the absolute between-slot differences in mutual information and uncertainty as continuous parametric modulators. The event-related regressors and parametric modulators included in the first-level GLM are summarized in Table 4.

**Table 4.** Specification of the first-level GLM used for the whole-brain fMRI analysis.

| Regressor | Event onset | Duration | Parametric modulators | Trials |
|---|---|---|---|---|
| Stimulus phase | Trial onset | 3 s | \|Δ*MI*\|, \|Δ*H*\|, RT, \|Δ*EV*\| | Valid trials |
| Timeout | Trial onset | 3 s | — | Timeout trials |
| Response | Button press | 0 s | — | Valid responses |
| Feedback | Feedback onset | 1 s | — | Trials with feedback |

The four parametric modulators were defined as follows: |Δ*MI*| represents the absolute between-slot difference in mutual information (expected information gain); |Δ*H*| represents the absolute between-slot difference in uncertainty (entropy of the predictive state distribution); RT represents reaction time; and |Δ*EV* | represents the absolute between-slot difference in expected reward. The four parametric modulators were standardized to zero mean and unit standard deviation within each participant and included simultaneously without serial orthogonalization. Trials without a valid response were modeled with a separate timeout regressor. Task-event regressors were convolved with the canonical hemodynamic response function, and the six rigid-body head-motion parameters estimated during realignment (three translations and three rotations) were included as nuisance regressors.

We first tested for a positive association between neural activity and the absolute difference in mutual information (*β*_|Δ*MI*|_ *>* 0). This contrast revealed a significant cluster in the left posterior parietal cortex near the intraparietal sulcus (IPS; peak MNI coordinates: [*−*46, *−*52, 58]; *T* (39) = 4.79; cluster extent *k* = 464 voxels; cluster-level *p*_FWE_ = 0.018; Fig 4). In contrast, the corresponding positive contrast for the absolute difference in uncertainty (*β*_|Δ*H*|_ *>* 0) revealed no suprathreshold voxels at the initial voxel-wise threshold of uncorrected *p <* 0.001.

**Fig 4.**
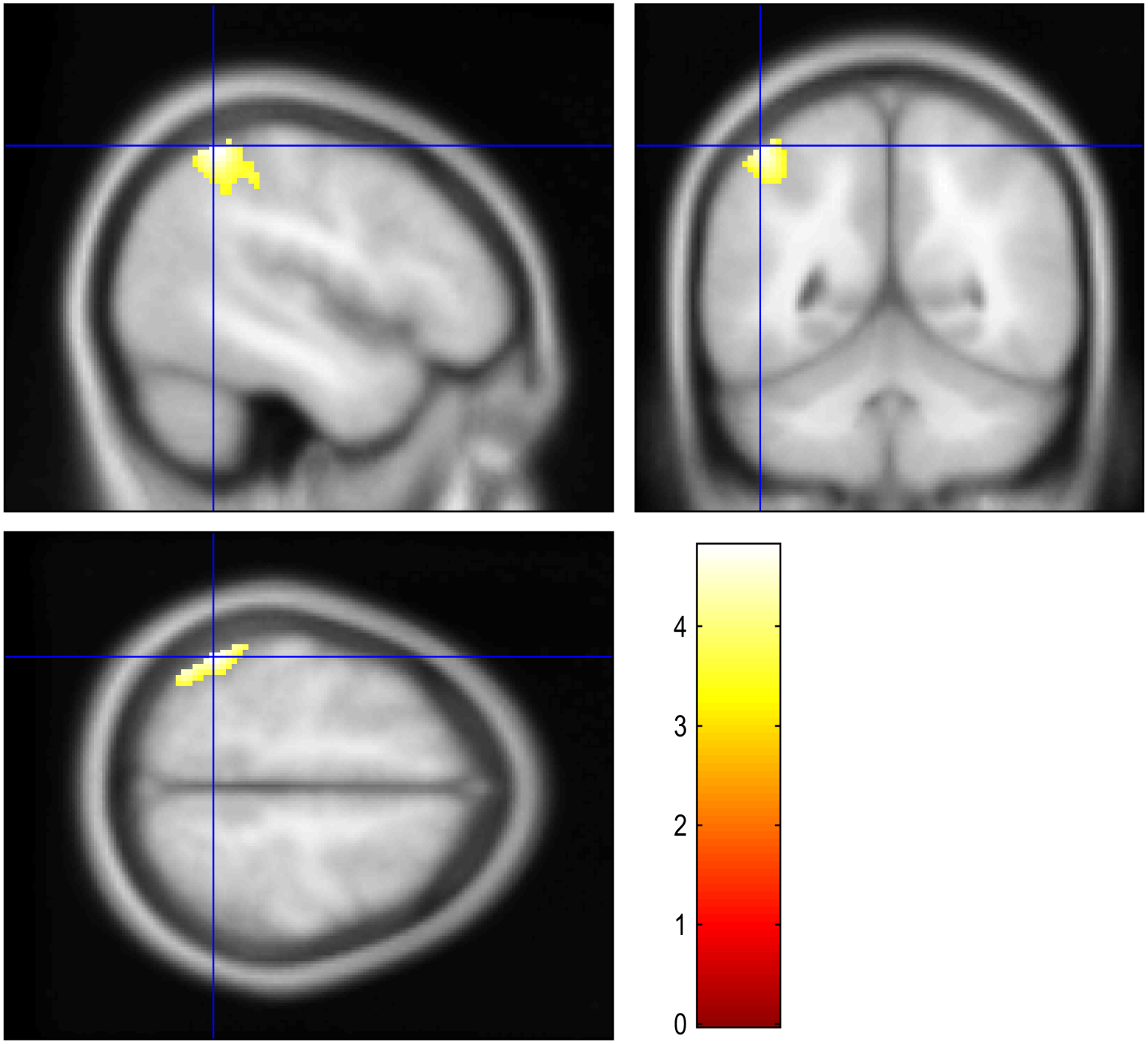
Whole-brain parametric modulation result for *β*_|Δ*MI*|_ *>* 0. A significant cluster was identified in the left parietal cortex near the intraparietal sulcus (peak MNI coordinates: [*−*46, *−*52, 58]; *k* = 464 voxels; cluster-level *p*_FWE_ = 0.018). Results are from a group-level random-effects analysis (*n* = 40). A voxel-wise threshold of uncorrected *p <* 0.001 and cluster-level family-wise error correction (*p*_FWE_ *<* 0.05) were applied.

We next directly compared the regression coefficients for mutual information and uncertainty. The contrast *β*_|Δ*MI*|_ *> β*_|Δ*H*|_ revealed a significant cluster in the left occipital cortex near the occipital pole (peak MNI coordinates: [*−*18, *−*96, *−*8]; *T* (39) = 5.11; *k* = 520 voxels; cluster-level *p*_FWE_ = 0.011; Fig 5). The reverse contrast, *β*_|Δ*H*|_ *> β*_|Δ*MI*|_, revealed no clusters surviving cluster-level FWE correction.

**Fig 5.**
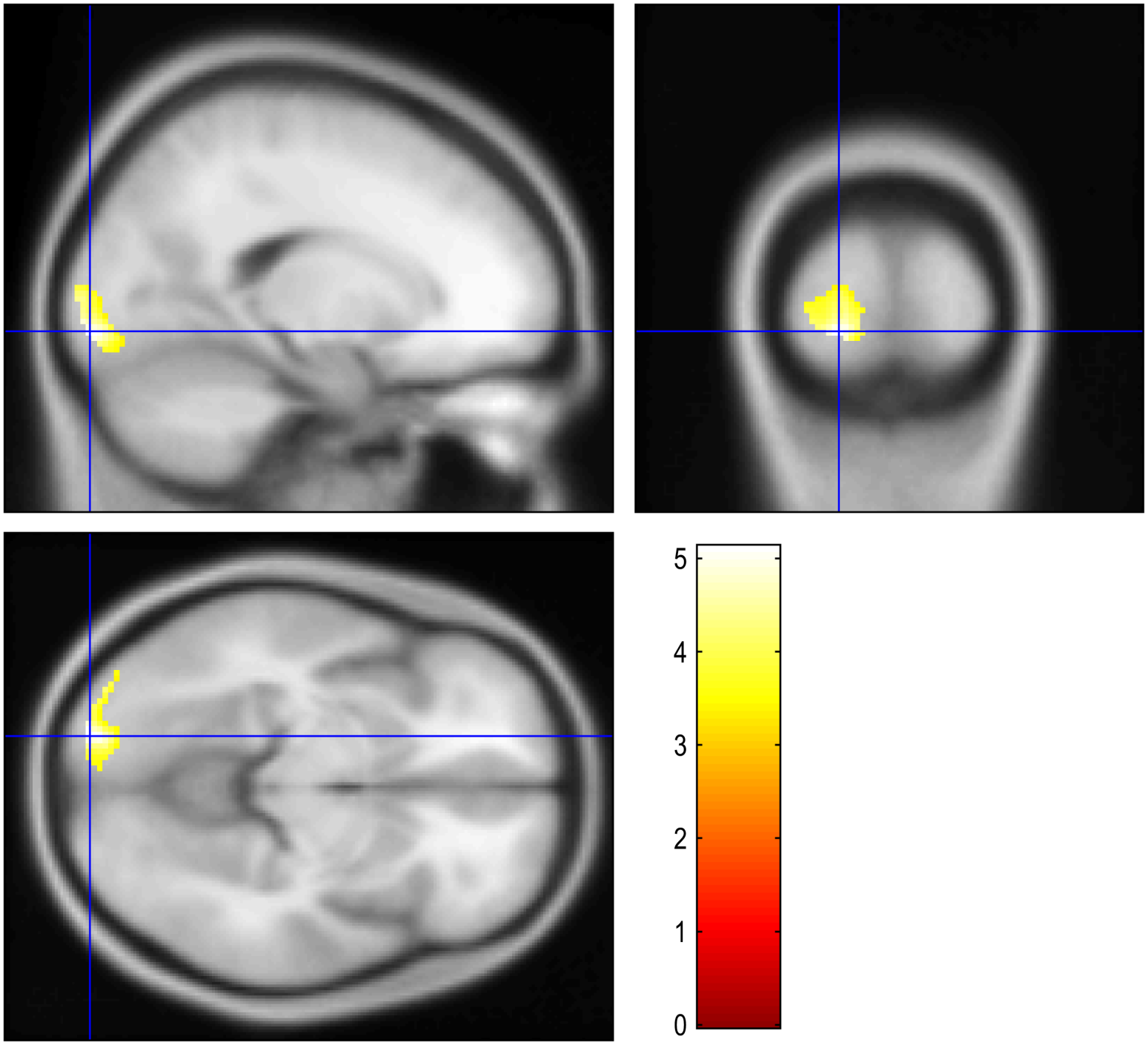
Whole-brain contrast: *β*_|Δ*MI*|_ *> β*_|Δ*H*|_. A significant cluster was identified in the left occipital cortex near the occipital pole (peak MNI coordinates: [*−*18, *−*96, *−*8]; *k* = 520 voxels; cluster-level *p*_FWE_ = 0.011). Results are from a group-level random-effects analysis (*n* = 40). A voxel-wise threshold of uncorrected *p <* 0.001 and cluster-level family-wise error correction (*p*_FWE_ *<* 0.05) were applied.

We further examined whether the right rostrolateral prefrontal cortex (RLPFC), which has previously been associated with relative uncertainty [5, 6], showed an association with differences in mutual information or uncertainty. To this end, we extracted the regression coefficients for |Δ*MI*| and |Δ*H*| from the a priori right RLPFC ROI (10-mm-radius sphere centered at MNI coordinates [36, 56, −8]). The mean regression coefficient for |Δ*MI*| was 0.049 *±* 0.043 (mean *±* SEM across participants), which was not significantly different from zero (*t*(39) = 1.15, two-sided *p* = 0.258, Bonferroni-corrected *p* = 0.774). The mean regression coefficient for |Δ*H*| was 0.101 *±* 0.045, showing a positive association at the uncorrected significance level (*t*(39) = 2.23, two-sided *p* = 0.032), but not after Bonferroni correction (corrected *p* = 0.095). A paired comparison between the two regression coefficients revealed no significant difference (mean difference, *β*_|Δ*MI*|_ *− β*_|Δ*H*|_ = *−*0.052; *t*(39) = *−*0.74, two-sided *p* = 0.465, Bonferroni-corrected *p* = 1.000; Fig 6).

**Fig 6.**
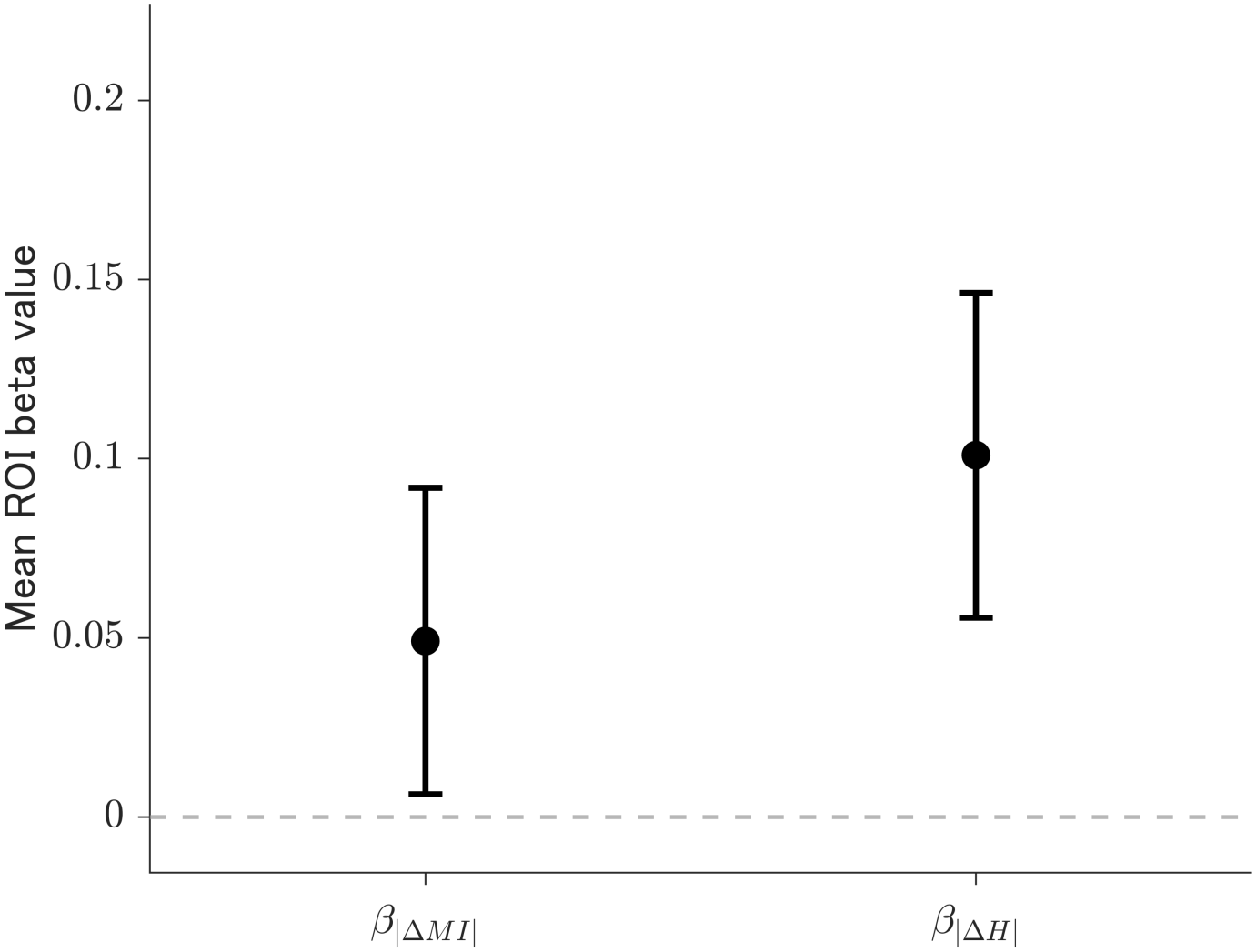
Regression coefficients for the absolute differences in mutual information and uncertainty in the right RLPFC ROI. The ROI was a 10-mm-radius sphere centered at MNI coordinates [36, 56, −8], based on [6]. Points indicate the mean regression coefficients across participants (*n* = 40), and error bars indicate *±*1 standard error of the mean (SEM). Two-sided one-sample *t* tests against zero yielded uncorrected and Bonferroni-corrected *p* values of 0.258 and 0.774 for *β*_|Δ*MI*|_, and 0.032 and 0.095 for *β*_|Δ*H*|_, respectively. The paired comparison between the coefficients was not significant (*t*(39) = *−*0.74, two-sided *p* = 0.465, Bonferroni-corrected *p* = 1.000).

In additional exploratory whole-brain analyses, the negative contrast for the absolute difference in uncertainty (*β*_|Δ*H*|_ *<* 0) revealed a significant cluster in the left occipital cortex near the occipital pole (peak MNI coordinates: [*−*16, *−*100, 10]; *T* (39) = 4.91; *k* = 738 voxels; cluster-level *p*_FWE_ = 0.002). No significant clusters were identified for the negative contrast of mutual information (*β*_|Δ*MI*|_ *<* 0). Response time showed a widespread positive association with neural activity (*β*_RT_ *>* 0; *k* = 63,802 voxels; cluster-level *p*_FWE_ *<* 0.001), whereas no significant clusters were identified for the negative contrast (*β*_RT_ *<* 0). The absolute difference in expected reward showed significant negative associations with neural activity in nine clusters (*β*_|Δ*EV* |_ *<* 0), whereas no significant clusters were identified for the positive contrast (*β*_|Δ*EV* |_ *>* 0). Detailed results of these exploratory analyses are provided in S2 Table and S3 Fig. An additional exploratory ROI analysis revealed a negative association between the absolute difference in expected reward and right RLPFC activity (*t*(39) = *−*4.575, two-sided uncorrected *p <* 0.001; S4 Fig).

## Discussion

The present study investigated a computational principle for shaping the motivation to explore states. By varying diagnosticity and volatility, we designed experimental conditions in which between-slot differences in mutual information *MI* and uncertainty *H* could be dissociated. The behavioral and fMRI findings provide convergent evidence that expected information gain contributes to exploratory decision-making beyond uncertainty alone, suggesting that incorporating expected uncertainty reduction provides a more comprehensive account of exploratory behavior and its associated neural activity.

The simulation results (Fig 1) indicate that mutual information *MI* increases as a function of both diagnosticity and volatility. When volatility is high, the entropy of the predictive distribution *H*[*q*(*s* | *π*)] increases. In other words, volatility makes state prediction more difficult. When volatility is low, once the state is identified, there is no uncertainty to be resolved. The state becomes fully predictable and the agent is likely to become “bored.” Diagnosticity enables clear inference of the state *s* from observations *o*, thereby reducing the expected entropy of the posterior distribution *H*[*q*(*s* | *o, π*)]. The agent experiences curiosity toward observations or actions that are expected to yield large information gains about uncertain states.

Volatility provides room for information gain, while diagnosticity ensures low uncertainty after information is acquired.

Guided by this relationship, we used agent-based simulations to design conditions that reduced the usual covariation between the magnitudes of between-slot differences in mutual information *MI* and uncertainty *H* (Fig 2). These conditions allowed us to examine neural responses associated with differences in mutual information while statistically accounting for differences in uncertainty. Thus, the experimental design provided a way to investigate whether neural activity reflects not only how uncertain the options are, but also how much uncertainty sampling an option is expected to resolve.

In the whole-brain analysis, the absolute between-slot difference in mutual information was positively associated with activity in the left posterior parietal cortex near the intraparietal sulcus (IPS; peak MNI coordinates: [*−*46, *−*52, 58]; Fig 4), after accounting for differences in uncertainty, expected reward, and response time. Singletary et al. [9] also reported representations of anticipated information-related quantities in posterior parietal and extrastriate cortices during decisions about purchasing information. Moreover, posterior parietal regions, particularly the dorsal parietal attention network, have been implicated in goal-directed, top-down attentional orienting [10]. A possible interpretation is therefore that activity in the present left parietal cluster reflects the allocation of attention toward options whose outcomes are expected to be informative.

Importantly, the positive association between mutual information differences and left parietal activity was observed with uncertainty differences included as a covariate. The result therefore cannot be attributed solely to the measured differences in prior uncertainty. Together with the functional interpretation suggested by previous research, this finding supports the neural relevance of expected information gain during exploratory decisions.

To assess the behavioral relevance of these quantities, we compared three active inference-based models: an uncertainty model, a mutual information model, and a posterior-entropy-adjusted MI model, along with a random-choice baseline model. The adjusted model yielded the lowest Bayesian information criterion (BIC) for 22 of 40 participants, compared with 12 participants for the uncertainty model, 5 for the standard mutual information model, and 1 for the random-choice model. Random-effects Bayesian model selection also strongly favored the adjusted model (protected exceedance probability, PXP = 0.9965; expected model frequency = 0.635). These results suggest that the posterior-entropy-adjusted MI model was more prevalent in the population than the other candidate models.

The standard mutual information model provided a poorer fit to participants’ choices than the uncertainty model. Furthermore, the fitted parameter *λ*, which controls the contribution of expected posterior uncertainty in the posterior-entropy-adjusted MI model, was relatively small (median = 0.247; interquartile range = 0.146–0.410). These findings suggest that uncertainty *H* played a greater role in explaining participants’ choices than mutual information *MI* under the present experimental conditions.

Nevertheless, on the first trial of Conditions 2 and 3, where the slots differed in mutual information but not in uncertainty or expected reward, participants selected the higher-*MI* slot significantly more often (S2 Fig).

These findings indicate that accounting for the expected reduction in uncertainty, in addition to uncertainty itself, provides a better explanation of participants’ choices.

Taken together, the present findings demonstrate that considering mutual information in addition to uncertainty provides a more comprehensive account of both participants’ choice behavior and associated neural activity. Although the contribution of expected posterior uncertainty relative to prior uncertainty needs to be adjusted to better explain participants’ choices, the converging behavioral and neural findings support the validity of active inference models incorporating expected information gain as a modeling framework for designing environments that promote exploration of hidden states.

Contrary to our initial hypothesis, the ROI analysis did not reveal a significant association between mutual information differences and right RLPFC activity. In contrast, a positive association with uncertainty differences was observed at the uncorrected significance level, consistent with previous findings by Badre et al. and Tomov et al. [5, 6]. These findings suggest that uncertainty and mutual information may play distinct roles in different brain regions during exploratory decision-making. For example, the right RLPFC may detect differences in uncertainty between options, whereas the left parietal cortex may evaluate whether attention should be directed toward an uncertain option based on its expected information gain. However, the regression coefficients for uncertainty and mutual information differences did not differ significantly, and thus the present results do not establish that the right RLPFC selectively encodes uncertainty differences over mutual information differences. In addition, our whole-brain analysis revealed an association between expected reward differences and activity in a region near the right RLPFC. An exploratory ROI analysis also suggested a negative association between expected reward differences and right RLPFC activity (S4 Fig). This finding may provide an additional clue to understanding the mechanisms underlying the contribution of the right RLPFC to exploratory behavior. One possible interpretation of right RLPFC function is that it monitors the relevance of alternative strategies and facilitates switching from the current strategy [11, 12]. From this perspective, the association between uncertainty differences and right RLPFC activity may reflect situations in which an alternative strategy (or slot) becomes potentially more favorable than the current one in terms of exploratory value. Similarly, the negative association with expected reward differences may reflect a reduced need to consider alternative strategies when a large reward difference makes continued selection of the more rewarding option advantageous. However, in the present experimental design, which was developed to dissociate uncertainty and mutual information differences, uncertainty and expected reward differences were not independently manipulated and may have been correlated. In particular, both differences were zero on the first trial of every condition. In the present study, these experimental conditions were designed to examine the effects of mutual information differences on neural activity and behavior independently of uncertainty and expected reward differences, by including trials in which only mutual information differed between slots. Consequently, the present experimental design makes it difficult to disentangle the respective contributions of uncertainty differences and expected reward differences to right RLPFC activity, highlighting an important direction for future research.

A contrast directly comparing the regression coefficients for mutual information *MI* and uncertainty *H* identified a cluster in the left occipital cortex (Fig 5). An exploratory analysis also revealed a cluster near the occipital pole in the negative contrast for uncertainty differences (*β*_|Δ*H*|_ *<* 0; S2 Table; S3 Fig). These results suggest that the cluster identified by the MI-versus-H contrast may have been driven, at least in part, by a negative association with uncertainty differences. A negative association between relative uncertainty and occipital activity was also reported by Tomov et al. [5]. However, the association observed in the present study may reflect visual attention to diagnosticity and volatility parameters specifically on the first trial (see S2 Text). Therefore, the negative association with uncertainty differences should be interpreted with caution.

In this study, we examined the relationship between differences in mutual information *MI* and neural activity under experimental conditions manipulating diagnosticity and volatility. As shown by the simulations (Fig 1), mutual information *MI* increases when both volatility and diagnosticity are high.

However, it is also conceivable that excessively high volatility may reduce the motivation to explore. For example, when an agent attempts to predict hidden states to achieve a goal, overly high volatility may diminish the value of exploration. Under high volatility, even if the state is identified through exploration, subsequent state predictions remain difficult. Consistent with this possibility, human learners preferentially allocate exploration toward activities that yield learning progress and away from effectively unlearnable activities [13]. The experimental conditions in this study examined exploratory motivation within a relatively low range of volatility. Investigating exploratory behavior and neural activity under conditions of extremely high volatility remains an important direction for future research.

Although *I*(*s*; *o* | *π*) captures one important aspect of motivation for exploration, it is unlikely to capture all aspects of exploratory motivation. In active inference, a novelty term has been proposed as a driver of exploration directed toward the generative model itself [14]. In addition, agents may seek information about past states or states in the more distant future. The mutual information considered in this study corresponds to *I*(*s*_*t*+1_; *o*_*t*+1_ | *π*), representing information gain about the next time step relative to the current state.

Mathematical modeling of curiosity with respect to hidden states at different time steps or model parameters, as well as the investigation of their neural correlates, remains an important direction for future research.

Finally, the present findings have implications for the design of environments that elicit and sustain exploration. Diagnosticity and volatility provide two distinct, manipulable properties of the information available to an agent. Increasing diagnosticity—for example, by making relevant cues clearer or providing less noisy feedback—can enhance the amount of information obtained from observation. Moderate volatility can renew uncertainty over time, maintaining opportunities for further learning, although excessive volatility may undermine the longer-term value of the acquired information. By using an agent-based simulation to design conditions that dissociated information gain from prior uncertainty, and then examining behavior and neural activity under those conditions, this study illustrates a computationally informed approach to studying and potentially shaping exploratory motivation. More generally, the results suggest that environments may encourage exploration not merely by making outcomes uncertain, but by making that uncertainty meaningfully resolvable.

## Methods

### Simulation of the effects of diagnosticity and volatility on mutual information

To characterize how diagnosticity and volatility influence mutual information *MI*, we performed a grid-based simulation. Hidden states *s* and observations *o* were represented on a discrete state space with 100 possible values. For each hidden state, the observation model *p*(*o* | *s*) was constructed as a Gaussian-shaped probability vector over observations, centered on the corresponding state value. Because the state and observation spaces were finite, we applied a periodic boundary correction when constructing this vector, such that probability mass extending beyond one end of the space was added back from the opposite end. This procedure avoided edge effects for states near the boundaries. For each hidden state *s*, the resulting vector over observations was normalized so that ∑_*o*_ *p*(*o* | *s*) = 1. Thus, each column of the observation matrix represented a valid conditional probability distribution over observations given a hidden state. The standard deviation of the observation model, *σ*_*A*_, was varied from 0.5 to 15.0 in 60 equally spaced steps. Smaller values of *σ*_*A*_ corresponded to higher diagnosticity, because observations more precisely discriminated between hidden states. The predictive distribution over hidden states, *q*(*s* | *π*), was defined as a Gaussian-shaped probability distribution over the same discrete state space, with its mean fixed at the center of the state space. Its standard deviation was also varied from 0.5 to 15.0 in 60 equally spaced steps. This manipulation was used to approximate the uncertainty in predicted future states induced by volatility in the state transition model. The predictive distribution was normalized so that ∑_*s*_ *q*(*s* | *π*) = 1. For each combination of the observation model standard deviation and the predictive state standard deviation, we computed the predicted observation distribution from the observation model and the predictive state distribution. Mutual information *MI* was then calculated using Eq. (1). The resulting values were plotted as a function of diagnosticity, expressed as 1*/σ*_*A*_, and volatility-related uncertainty, expressed as the standard deviation of *q*(*s* | *π*).

### Active inference

Active inference is a mathematical framework that explains recognition and learning as the minimization of variational free energy (*VFE*), and decision-making as the minimization of expected free energy (*EFE*) [15]. In this study, we implemented a discrete active inference model using a partially modified version of the Python library pymdp [16].

The posterior beliefs were computed using a marginal message passing scheme [17] based on all observations within the same block. For the states at all time points, the computation in Eq. (3) was iterated, and variational updates were performed to minimize VFE [15]. Here, *A* denotes the observation model, *B* the state transition model, and *σ* the softmax function.

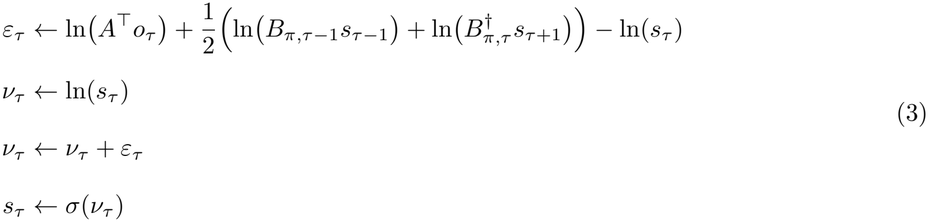

An active inference agent stochastically selects policies with lower expected free energy. After the action selection probabilities are computed according to Eq. (5), the actual action is sampled from this distribution. The second term in Eq. (5) is referred to as pragmatic value and represents expected utility, which in the two-armed bandit task is correlated with the expected reward. Note that, in the analysis of the neuroimaging experiment, the calculations of mutual information *MI* and uncertainty *H* are based on the participants’ actual behavioral data, and the decision-making algorithm described here is not used.

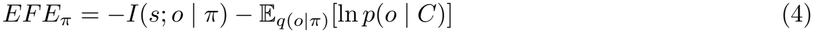

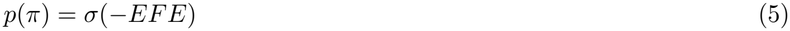

### Generative model specification in the two-armed bandit task

Fig 7 shows the factor graph of the generative model in the two-armed bandit task. Payoffs are determined based on the mean payoff of each slot. Therefore, the observation *o* was defined as the payoff emitted from each slot, and the hidden states *s* were defined as the mean payoffs of the slots. Consistent with the experimental setup, both observations and hidden states can take integer values from 1 to 100.

**Fig 7.**
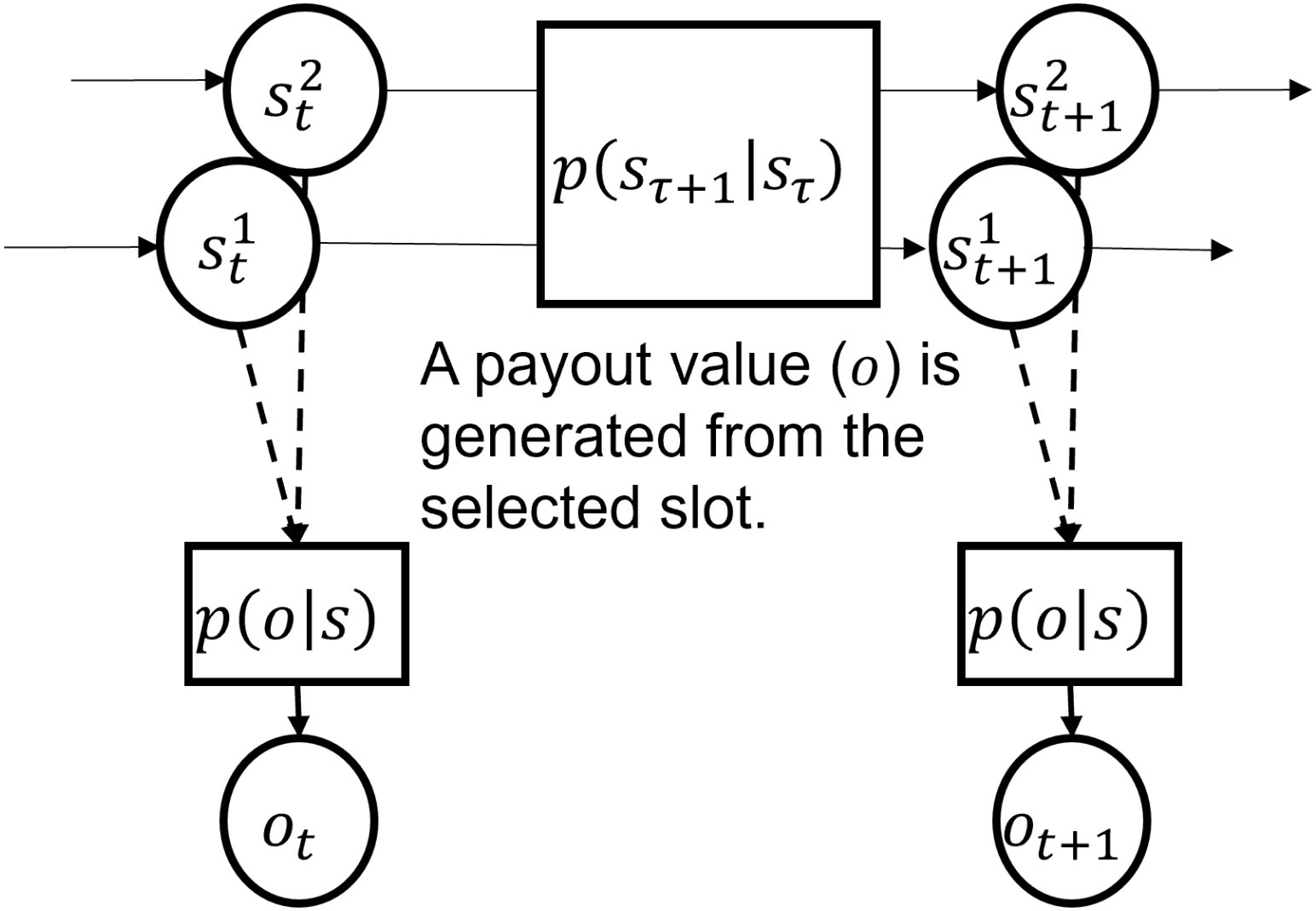
Factor graph of the generative model in the two-armed bandit task. The hidden states *s* correspond to the mean payoffs of each slot, and the observations *o* correspond to the payoffs emitted from the slots.

At the beginning of each block, participants had no knowledge of the mean payoffs of the two slots.

Accordingly, a uniform prior distribution was assigned to each slot.

The payoff is sampled from a Gaussian distribution with standard deviation *σ*_*A*_, centered on the mean payoff of the selected slot. Thus, the observation model is given as in Eq. (6). Because a discrete model is used, we first defined the matrix using probability density vectors based on Eq. (6) and then normalized it along the columns so that each column represents a valid probability distribution over observations for each state.

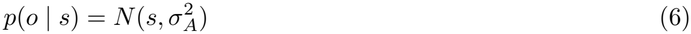

The mean payoff evolves over trials according to Gaussian noise with standard deviation *σ*_*B*_. Accordingly, the state transition model is given as in Eq. (7). After defining the matrix using probability density vectors based on Eq. (7), it was normalized along the columns so that each column represents a probability distribution over next states conditioned on each state at time *τ* .

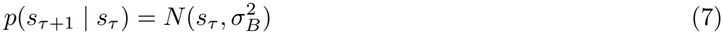

Participants make decisions with the goal of maximizing the obtained payoff. To capture this, we defined a preference distribution in which higher payoffs are more desirable. According to prospect theory [18], the preference function is concave for rewards and convex for losses. We first assigned each possible payoff a preference value using a logistic function and then applied the softmax function across all possible payoff values so that the resulting preference distribution summed to one, as shown in Eq. (8). In the simulations underlying Fig 2, we provisionally set *c*_pre_ = 10, *o*_mid_ = 65, and *b* = 0.06. Mutual information *MI* and uncertainty *H*, computed using the participants’ behavioral and observation data, are independent of the preference specification. Therefore, the neuroimaging results are independent of the preference settings described here.

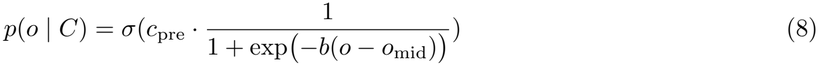

### Control of differences in uncertainty *H*[*q*(*s* | *π*)] and mutual information *I*(*s*; *o* | *π*) via precisions in the two-armed bandit task

We simulated participants’ decision-making, as well as the differences in mutual information *MI* and uncertainty *H* experienced by participants, under manipulations of the diagnosticity and volatility of the two slots. The first, third, and fourth trials of Condition 1 (Fig 2i) exhibited small differences in both mutual information *MI* and uncertainty *H*, and were therefore classified as *TA*_0_ trials. Because the agent had no prior prediction about the mean payoff values, uncertainty *H* was maximal for both slots on the first trial.

Thus, there was no difference in uncertainty *H* between the slots, and because the slots did not differ in diagnosticity, there was also no difference in mutual information *MI*. Moreover, when the agent selected different slots on the first and second trials, the mean payoff values of both slots could be fully identified. Consequently, in the third and fourth trials, both uncertainty *H* and mutual information *MI* were reduced to zero for both slots. In the first trial of Conditions 2 and 3 (Fig 2(ii, iii)), because the agent had no prior prediction about the mean payoff values, there was no difference in uncertainty *H* between the slots; however, the slots differed in diagnosticity. Therefore, these trials were classified as *TA*_*I*_ trials, in which the difference in uncertainty *H* was small but the difference in mutual information *MI* was large. Interestingly, in the third and fourth trials, the relative magnitudes of the differences in mutual information *MI* and uncertainty *H* are reversed between Conditions 2 and 3. In Condition 2, after each slot is explored once in the first two trials, uncertainty *H* about the mean payoff remains only for the low-diagnosticity slot. However, since that slot has already been sampled once, the expected reduction in uncertainty, quantified as mutual information *MI*, is small. Therefore, the third and fourth trials in Condition 2 correspond to *TA*_*H*_ . In Condition 3, after the first two trials, the difference in uncertainty *H* is smaller than in Condition 2, because even the high-diagnosticity slot retains uncertainty *H* due to volatility. The difference in uncertainty *H* between slots is small, while diagnosticity differs. As a result, a large difference in mutual information *MI* is predicted in the third and fourth trials of Condition 3. By combining differences in diagnosticity with volatility, we ensured that *TA*_*I*_ trials occur not only in the first trial.

### Participants

Participants were recruited through an open call posted on an online participant recruitment platform. Eligible candidates were native Japanese-speaking university or graduate students aged 20–40 years who had normal or corrected-to-normal vision (*≥* 1.0) and self-reported no neurological diseases or disorders. After screening, 40 participants were included in the fMRI experiment (20 males and 20 females, based on self-report).

Before the fMRI experiment, candidate participants were screened using the Japanese Intellectual Curiosity Scale [8]. Because the task required exploratory behavior to identify the mean payoff value of each slot, we focused on the six-item specific curiosity subscale and computed each participant’s mean score. To exclude individuals with extremely low specific curiosity, we set an a priori lower-tail exclusion threshold using the data reported in the original scale-development study. The threshold was defined as Md *−* 2 *×* 1.4826 *×* QD, where Md and QD denote the median and quartile deviation, respectively. Based on the reported median (3.17) and quartile deviation (0.50) for specific curiosity [8], the exclusion threshold was 1.6874. Candidate participants scoring below this threshold were excluded from the fMRI experiment; this criterion resulted in the exclusion of one candidate participant.

Participants were compensated 4,980 yen for their participation. The experiment was conducted in accordance with institutional guidelines and was approved by the Research Ethics Committee of the Graduate School of Engineering, The University of Tokyo (approval number: KE25-61). Participants were recruited between 3 November 2025 and 11 February 2026. All participants provided written informed consent before participation. The study was conducted in accordance with the ethical principles of the Declaration of Helsinki.

### Experimental design

We used a modified version of a previously described two-armed bandit task [5]. The experiment employed a within-subject design with three conditions defined by diagnosticity and volatility (Table 2). Participants completed 18 blocks for each condition. The order of conditions was randomized and counterbalanced across participants. Each block consisted of four slot-choice trials. In each trial, participants selected one of the two slots and received a payoff. They were instructed to aim to obtain as high a reward as possible on each trial.

At the beginning of each block, the mean payoff of each slot was randomly initialized from values between 1 and 100. Each slot was assigned parameters *σ*_*A*_ and *σ*_*B*_ corresponding to the diagnosticity and volatility conditions, and participants could explicitly view these parameter values. The payoff was sampled within the range of 1 to 100 from a Gaussian distribution with standard deviation *σ*_*A*_, centered on the mean payoff. The mean payoff evolved over trials within the range of 1 to 100 according to Gaussian noise with standard deviation *σ*_*B*_. Each slot was assigned a random color, which remained constant within a block but changed across blocks. This color was irrelevant to the reward.

Fig 3 illustrates the sequence of events within a single trial. At trial onset, participants viewed the two slots and the history of their choices within the current block, and considered which slot to select for 3 seconds. They then chose one of the slots by pressing a button with the left or right thumb. The selected slot was highlighted. After a randomly jittered inter-stimulus interval (ISI) of 1–3 seconds, participants received feedback indicating the number of points obtained from that slot. The feedback was presented for 1 second, followed by an inter-trial interval (ITI) adjusted so that the total trial duration was 12 seconds, after which the next trial began. During the ITI, a white fixation cross was displayed. If participants failed to respond within 2 seconds, no feedback was provided, and after the ISI, the trial proceeded directly to an ITI with a red fixation cross. Before each block, there was a 6-second inter-block interval, during which a “New game is starting” message was presented for 3 seconds, followed by a fixation cross for 3 seconds. Additionally, fixation crosses were presented for 9 seconds at both the beginning and the end of the scan to allow for scanner stabilization and to account for hemodynamic delay. The experiment was implemented using Presentation (Neurobehavioral Systems, Berkeley, CA, USA).

### Computational model comparison of choice behavior

To examine the explanatory value of uncertainty *H* and mutual information *MI* for exploratory behavior, we compared three active inference-based models of participants’ choices: an uncertainty model, a mutual information model, and a posterior-entropy-adjusted MI model. All three models shared the same generative model and belief-updating procedure described above, but differed in how they evaluated the epistemic value of each policy. As a baseline, we additionally evaluated a random-choice model that assigned equal probabilities (0.5) to the two options on every valid trial and had no free parameters. All four candidate models were included in the participant-level BIC comparisons and group-level random-effects Bayesian model selection.

For the computational model comparison, we introduced a parameterized form of expected free energy (*EFE*) for each policy *π*, defined as follows:

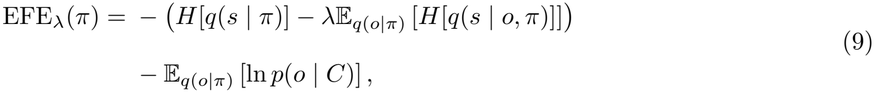

where *λ* determines the contribution of the uncertainty expected to remain after an observation. The expression in parentheses represents the epistemic value, whereas the final expectation represents the pragmatic value.

In the uncertainty model, *λ* was fixed at 0, so that the epistemic component depended only on uncertainty before observation. In the mutual information model, *λ* was fixed at 1, recovering the standard *EFE* formulation that combines expected information gain about hidden states with pragmatic value, as commonly used in active inference without parameter learning. In the posterior-entropy-adjusted MI model, *λ* was treated as a free parameter constrained to 0 *< λ <* 1, allowing the contribution of expected posterior uncertainty to be estimated from participants’ choices.

For each active inference-based model, beliefs about the hidden states were updated using marginal message passing based on participants’ actual choices and observed payoff outcomes within each block. Choice probabilities were calculated by applying a softmax function to the negative expected free energy multiplied by a choice precision parameter *γ >* 0, softmax(*−γ* EFE_*λ*_(*π*)). The parameter *γ* controls the stochasticity of policy selection, with larger values producing more deterministic choices. We fitted *γ* separately for each participant and each active inference-based model. The fitted value of *γ* was held constant throughout the task and was not updated across trials. The two reward-preference parameters in Eq. (8), *c*_pre_ and *o*_mid_, were also fitted separately for each participant. The parameter *c*_pre_ controls the precision of the preference distribution, with larger values increasing the relative influence of pragmatic value on policy selection. The parameter *o*_mid_ determines the inflection point of the sigmoid function used to construct the preference distribution, corresponding to the reward value at which the sigmoid function changes most rapidly. For the behavioral model fitting, the parameter *b* in Eq. (8) was fixed at 0.05. Thus, the uncertainty and mutual information models each had three free parameters, whereas the posterior-entropy-adjusted MI model had four, including *λ*. The random-choice model had no free parameters.

Model parameters were estimated separately for each participant by minimizing the negative log-likelihood of their observed choices. Trials without a valid response were excluded from the likelihood calculation. Parameter optimization used 10 random initializations of the Adam optimizer [19], followed by BFGS [20–23] refinement from the best initialization.

Model fit was compared using the Bayesian information criterion (BIC) [24]:

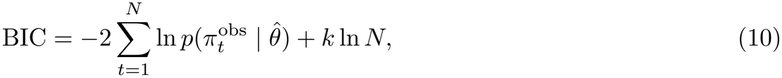

where 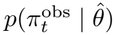 is the probability assigned to the policy corresponding to the participant’s observed choice at trial *t*, calculated using the fitted model parameters 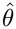 and the beliefs updated from the preceding trials. Here, *N* is the number of valid choice trials, and *k* is the number of free parameters. Lower BIC values indicate better fit after penalizing model complexity.

For group-level model comparison, we performed random-effects Bayesian model selection (BMS) [7, 25]. Following Tomov et al. [5], the log model evidence for each participant *i* and model *k* was approximated as log *p*(*D*_*i*_ | *M*_*k*_) *≈ −*0.5 BIC_*ik*_.

Population model frequencies were estimated using variational Bayes with a symmetric Dirichlet prior with a concentration parameter of 1 for each model [25]. Exceedance probabilities (XP) were estimated using 10^6^ Monte Carlo samples drawn from the posterior Dirichlet distribution.

We then calculated protected exceedance probabilities (PXP) following Rigoux et al. [7]. The PXP represents the probability that a given model is more frequent in the population than any other model, while accounting for the possibility that apparent differences in model frequencies arise by chance. This correction incorporates the Bayesian omnibus risk (BOR), which represents the posterior probability of the null hypothesis that all models have equal population frequencies. Equal prior probabilities were assigned to the null and alternative hypotheses.

### Statistical analysis of first-trial choices

First-trial choice data from Conditions 2 and 3 were aggregated at the participant level before statistical testing. We compared the number of choices of the high-diagnosticity and low-diagnosticity slots using a two-sided Wilcoxon signed-rank test because the paired choice counts were not assumed to be normally distributed. The effect size for the Wilcoxon signed-rank test was calculated as 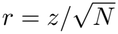, where *N* denotes the number of participants. No covariates were included in the behavioral statistical analysis. Trials without a valid response were excluded from the behavioral analysis.

### fMRI data acquisition

For fMRI, we used the 3T MAGNETOM Prisma (Siemens Medical Systems, Erlangen, Germany) with a gradient-echo echo-planar imaging (EPI) sequence. The repetition time (TR) was 3,000 ms, and the echo time (TE) was 30 ms. Furthermore, volumes were acquired with 96 interleaved slices, a flip angle of 83^*°*^, a field of view of 192 *×* 192 mm, an acquisition matrix of 94 *×* 94, and a voxel size of approximately 2.04 *×* 2.04 *×* 1.5 mm. The multiband acceleration factor and in-plane parallel imaging acceleration factor were both 2. A single run of 998 volumes was acquired for each participant.

In contrast, for anatomical MRI, we used a T1-weighted gradient-echo pulse sequence (TR = 2,300 ms, TE = 2.26 ms; field of view = 256 mm; voxel dimensions = 1 × 1 × 1 mm) that facilitated localization. All 40 scanned participants were included in the analysis.

### fMRI data preprocessing and analysis

Whole-brain activity was analyzed using Statistical Parametric Mapping (SPM25; Wellcome Department of Cognitive Neurology, London, UK), while regression coefficients within a region of interest (ROI) were extracted using SPM12 with the MarsBaR toolbox. Functional images underwent realignment and unwarping, followed by coregistration of the mean EPI image to the participant’s T1-weighted structural image. The T1-weighted image was segmented to estimate forward deformation fields, which were used to normalize the realigned and unwarped EPI images to Montreal Neurological Institute (MNI) space with a voxel size of 2 *×* 2 *×* 2 mm. The normalized images were then spatially smoothed using an 8-mm full-width at half-maximum Gaussian kernel. No separate slice-timing correction or fieldmap-based susceptibility distortion correction was performed.

A general linear model (GLM) was employed to conduct first-level analysis. The stimulus phase (phase 1 in Fig 3), which preceded the response instruction cue, was modeled as a task-related regressor, with an onset corresponding to the beginning of each trial and a duration of 3 seconds. Four first-order parametric modulators were included for this event: the absolute between-slot difference in mutual information (|Δ*MI*|), the absolute between-slot difference in uncertainty (|Δ*H*|), response time (RT), and the absolute between-slot difference in expected reward (|Δ*EV* |). RT was defined as the time interval between the onset of the response instruction cue and the participant’s button press. Because participants could deliberate over their choices during the preceding 3-second stimulus phase, RT did not necessarily reflect the total time spent on decision-making.

The mutual information, uncertainty, and expected reward differences were computed on a trial-by-trial basis from participants’ observed payoff outcomes and choice histories using the active inference model. To calculate expected reward, we first obtained the predictive distribution over the payoff for each candidate slot *j ∈ {*1, 2*}* from the current posterior belief 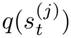 about its mean payoff:

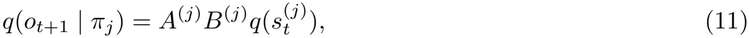

where *π*_*j*_ denotes the policy of selecting slot *j*, and *A*^(*j*)^ and *B*^(*j*)^ are the corresponding observation and state-transition matrices (Eqs. (6) and (7)). The expected reward of each slot and the absolute between-slot difference were then defined as

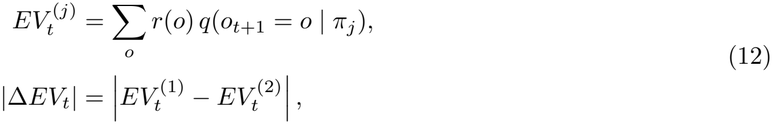

where *r*(*o*) denotes the numerical reward value corresponding to observation *o*. Unlike the pragmatic value term in Eq. (5), this expected reward measure was calculated directly from the predicted payoff distribution and did not depend on the preference distribution *p*(*o* | *C*).

For each participant, all four parametric modulators were standardized to have zero mean and unit standard deviation and entered simultaneously without serial orthogonalization. This enabled us to estimate the association of each regressor with neural activity while accounting for the other regressors.

Response and feedback events were modeled as separate regressors, with durations of 0 and 1 second, respectively; trials without a valid response were modeled with a separate timeout regressor. All event-related regressors were convolved with the canonical hemodynamic response function (HRF), without temporal or dispersion derivatives. The six rigid-body head-motion parameters estimated during realignment (three translations and three rotations) were included as nuisance regressors. A high-pass filter with a cutoff of 128 seconds was applied, and temporal autocorrelations were modeled using a first-order autoregressive process (AR(1)).

For the second-level whole-brain analysis, participant-level contrast images were entered into one-sample *t* tests (*n* = 40). We examined four hypothesis-related contrasts: *β*_|Δ*MI*|_ *>* 0, *β*_|Δ*H*|_ *>* 0, *β*_|Δ*MI*|_ *> β*_|Δ*H*|_, and *β*_|Δ*H*|_ *> β*_|Δ*MI*|_. To further characterize the associations between neural activity and the four parametric modulators, we additionally examined the negative contrasts for mutual information (*β*_|Δ*MI*|_ *<* 0) and uncertainty (*β*_|Δ*H*|_ *<* 0), as well as both positive and negative contrasts for response time (*β*_RT_ *>* 0 and *β*_RT_ *<* 0) and expected reward differences (*β*_|Δ*EV* |_ *>* 0 and *β*_|Δ*EV* |_ *<* 0). These additional contrasts were treated as exploratory. In the group-level whole-brain analysis, clusters were defined using a voxel-wise threshold of uncorrected *p <* 0.001, and statistical significance was determined at the cluster level using family-wise error (FWE) correction (*p <* 0.05). Cluster-level FWE correction was applied separately to each contrast, without additional correction across contrasts.

We also examined the a priori right rostrolateral prefrontal cortex (RLPFC) ROI based on Badre et al. [6], as also employed by Tomov et al. [5]. The ROI was defined as a sphere with a 10-mm radius centered at MNI coordinates [36, 56, *−*8]. For each participant, the first-level regression coefficients for |Δ*MI*| and |Δ*H*| were averaged across voxels within the ROI using MarsBaR with SPM12. The participant-level coefficients (*n* = 40) were tested against zero using one-sample *t* tests and were directly compared using a paired *t* test. Two-sided tests were used for the three ROI comparisons, and Bonferroni correction was applied to account for multiple comparisons. Following the exploratory whole-brain analysis, we also examined the association between the absolute difference in expected reward (|Δ*EV* |) and activity in the same right RLPFC ROI. This post hoc ROI analysis was treated as exploratory, and the regression coefficients were evaluated using a two-sided one-sample *t* test without additional correction for multiple comparisons.

## Acknowledgements

This work was supported by JSPS KAKENHI Grant Number 25H01132. Takuma Miyaguchi was supported by JST SPRING, Grant Number JPMJSP2108.

## Author contributions

**Conceptualization:** Takuma Miyaguchi, Shin Nishimura, Kazutaka Ueda, Hideyoshi Yanagisawa.

**Methodology:** Takuma Miyaguchi, Shin Nishimura, Kazutaka Ueda, Hideyoshi Yanagisawa.

**Software:** Takuma Miyaguchi, Shin Nishimura.

**Investigation:** Takuma Miyaguchi, Shin Nishimura, Kazutaka Ueda.

**Data curation:** Takuma Miyaguchi.

**Formal analysis:** Takuma Miyaguchi, Shin Nishimura, Kazutaka Ueda.

**Writing – original draft:** Takuma Miyaguchi.

**Writing – review & editing:** Kazutaka Ueda, Hideyoshi Yanagisawa.

**Supervision:** Hideyoshi Yanagisawa.

**Funding acquisition:** Hideyoshi Yanagisawa.

## Data availability

All behavioral data and analysis results on information contents are available on Zenodo at https://doi.org/10.5281/zenodo.24329582. The source data for the ROI analysis plots are provided in S1 Data. The code used for the simulations and analyses in this study is available on Zenodo at https://doi.org/10.5281/zenodo.24365516. Unthresholded group-level whole-brain statistical maps are available on NeuroVault at https://identifiers.org/neurovault.collection:25241.

## Supporting information

**S1 Text. Detailed instructions provided to participants**.

**S2 Text. Sensitivity analysis of the negative association between uncertainty differences and left occipital activity**.

**S1 Fig. Scatter plot of the absolute differences between slots in** *H*[*q*(*s* | *π*)] **and** *I*(*s*; *o* | *π*), **computed from participants’ behavioral and observation (payoff outcomes) data**.

**S2 Fig. Slot-choice results on the first trial of Conditions 2 and 3**. The two slots differed in diagnosticity and mutual information *MI*, but not in uncertainty *H* or expected reward. Box plots show the distribution of slot-choice counts across participants (*n* = 40). The center line indicates the median, boxes indicate the interquartile range, and whiskers extend to the most extreme data points within 1.5 times the interquartile range. Statistical significance was assessed using a two-sided Wilcoxon signed-rank test. Three asterisks indicate *p <* 0.001.

**S3 Fig. Exploratory whole-brain parametric modulation results**. (A) Negative association with the absolute difference in uncertainty (*β*_|Δ*H*|_ *<* 0). (B) Positive association with response time (*β*_RT_ *>* 0). (C) Negative association with the absolute difference in expected reward (*β*_|Δ*EV* |_ *<* 0). Only clusters surviving cluster-level family-wise error (FWE) correction (*p*_FWE_ *<* 0.05), with an initial voxel-wise threshold of uncorrected *p <* 0.001, are displayed. Results are from a group-level random-effects analysis (*n* = 40).

**S4 Fig. Exploratory association between the absolute difference in expected reward and activity in the right RLPFC ROI**. The ROI was a 10-mm-radius sphere centered at MNI coordinates [36, 56, −8], based on [6]. The point indicates the mean regression coefficient across participants (*n* = 40), and the error bar indicates *±*1 standard error of the mean (SEM). A two-sided one-sample *t* test against zero yielded *t*(39) = *−*4.575 (uncorrected *p <* 0.001).

**S1 Table. Whole-brain results for hypothesis-related contrasts**. Significant clusters identified for the contrasts *β*_|Δ*MI*|_ *>* 0, *β*_|Δ*H*|_ *>* 0, *β*_|Δ*MI*|_ *> β*_|Δ*H*|_, and *β*_|Δ*H*|_ *> β*_|Δ*MI*|_. Peak MNI coordinates, t statistics, cluster extents, and cluster-level FWE-corrected p-values are reported. Contrasts without significant clusters are indicated.

**S2 Table. Whole-brain results for exploratory contrasts**. Significant clusters identified for the negative contrasts of mutual information (*β*_|Δ*MI*|_ *<* 0) and uncertainty (*β*_|Δ*H*|_ *<* 0), and the positive and negative contrasts of response time (*β*_RT_ *>* 0 and *β*_RT_ *<* 0) and expected reward differences (*β*_|Δ*EV* |_ *>* 0 and *β*_|Δ*EV* |_ *<* 0). Peak MNI coordinates, t statistics, cluster extents, and cluster-level FWE-corrected p-values are reported. Contrasts without significant clusters are indicated.

**S1 Data. Source data for the ROI analysis plot**. Participant-level regression coefficients for the absolute between-slot differences in mutual information (|Δ*MI*|), uncertainty (|Δ*H*|), and expected value (|Δ*EV* |), extracted from the a priori defined right RLPFC ROI.

